# An improved insect flight-interception trap system for flexible, user-friendly biodiversity monitoring

**DOI:** 10.64898/2026.11.29.770024

**Authors:** T.R. Hartke, A. Kirse, V.C. Prenzel, M. Wittenhorst, C. Bohacz, K. Misof, F. Thienenkamp, K. Darmstädter, D. Ott, C. Scherber

## Abstract

1. Large-scale insect biodiversity monitoring will require flexible, user-friendly methods which introduce minimal disruption to the habitat or the use of the land. Here we present an improved flight-interception trap based on a step-in fence post and translucent vanes, and compare insect catches between our trap, commercial vane traps, and Malaise traps.
2. Our system is durable, portable, simple to deploy and maintain, and can be easily modified to address different questions or sampling scenarios. We show that translucent vanes reduce the amount of biomass collected in the trap compared to commercially available solid-coloured vanes.
3. As anticipated, the collected communities differ between traps with translucent vanes, traps with solid-coloured vanes, and Malaise traps, indicating great potential for application-specific adjustments to the trap configuration for broad-spectrum collection or targeted sampling.
4. This open-source sampling platform can provide the basis for practical large-scale, minimally disruptive insect biodiversity monitoring.

## Introduction

Improved understanding of biodiversity change will require large-scale sampling and monitoring efforts (Moersberger et al., 2024). While practical scalable methods have been developed for some individual taxa (e.g. mosquito monitoring, Micocci et al., 2024; wild bees, Klaus et al., 2024), monitoring of arthropod communities as a whole currently relies on methods that are labor-intensive, complicated, or otherwise not easily scalable (reviewed in Montgomery et al., 2021). This includes traditional trapping methods such as Malaise traps, which capture large volumes of mainly flying but also crawling arthropods (Geiger et al., 2016; Uhler et al., 2022), require skilled set-up and maintenance, and have a large footprint (Chiavassa et al., 2024). Technologies such as molecular methods, computer vision, autonomous acoustic monitoring and radar-based remote sensing are currently expensive and not yet adequate to meet the need for wide-spread, fine-grained, holistic insect monitoring (van Klink et al., 2024).

Monitoring arthropod communities in stakeholder-driven research projects requires traps that can be deployed repeatedly without interfering with routine management operations. Such research projects require a sampling device that is compact, portable, quick and easy to deploy and re-deploy, easily maintained by non-specialists, and capable of standardized sampling across multiple sites and sampling periods. Because the objective of most projects is to quantify local effects of management practices and treatments, the sampling device should minimise active attraction of insects to reduce the spatial extent from which individuals are drawn into the sample.

Existing commercially available traps only partly meet all of these demands. We therefore developed a vane trap and associated deployment system optimised for use in managed landscapes. Different trap colours attract different communities both of pollinators (Rentería and Brehm, 2025; Acharya et al., 2022; Hall, 2018) and of insects in general (Fajemisin et al., 2023; Short et al., 2023, Hall and Reboud, 2019; Campbell and Hanula, 2007), and intensity and reflectance of (the same) colours changes attractiveness (Hall and Reboud 2019; Acharya et al. 2022; Vrdoljak and Samways, 2012), with coloured traps consistently capturing more individuals than colourless traps (Fajemisin et al. 2023). To reduce the beacon effect, in which active visual attraction draws flying insects from beyond the immediate sampling area (Moreira et al., 2016; Acharya et al., 2022; Fajemisin et al., 2023), the vane trap was constructed with translucent vanes rather than coloured attractants. Here we evaluated trap performance by comparing arthropod biomass and community composition collected by our traps, commercially available vane traps, and standard malaise traps, at five sites across four sampling dates in 2023. We expected that both vane trap types would collect less biomass than malaise traps, which are known to catch large volumes and a broad range of taxa (Geiger et al., 2016; Skvarla et al., 2021).

## Methods

### Vane trap design

The basis for our trap system is an ordinary step-in fence post. This provides a sturdy, transportable, removable base for attaching various additional sensors or devices. The flight interception portion of the trap consists of two crossed, laser-cut 3 mm polyacrylic vanes, roughly 20 cm x 12 cm. We chose translucent blue and yellow polyacrylic (Perspex 012 and 6T66, respectively, both of which fluoresce under UV light; transmission spectra can be found in the Zenodo archive).

The vanes are vertically and horizontally mirrored, with flanges and holes to accommodate optionally securing the vanes in the funnel or attaching a roof. The vanes are slid together and inserted into a 120 mm polypropylene funnel (VWR BRND148035; 120 mm top diameter, 30 mm bottom diameter, 60° wall angle). Funnels are prepared by cutting 4 vertical slits, 4 mm x 2,5 cm, starting 3 cm from the top of the funnel. Vanes can be (optionally) secured in the funnels with 1 mm coated wires. The collecting containers are 500 mL wide-mouth polyethylene bottles (VWR 215-5633P) with screw-top caps. A 38 mm diameter hole was cut into an extra set of caps; this cap fits snugly onto the bottom of the funnel with no gaps. If the hole is properly sized, there is no need to glue this connection.

The cap is held in an adjustable hose clamp (Fischer 79408) with an attached M8 nut. A locking nut holds the hose clamp in place on an 8 cm piece of 8 mm threaded stock. We enlarged the pre-drilled holes in the fence post slightly to facilitate mounting the vane trap. A second locking nut holds the trap securely on the outside of the fence post and a normal nut in the angle of the fence post allows the height of the trap to be adjusted; very windy sites may require use of a locking nut instead. User feedback was gathered from stakeholders deploying the traps under real-world conditions and researchers using them in experiments in managed landscapes. Complete instructions, including schematic and templates for the vanes, deployment instructions, and helpful tips, are available on Zenodo (see Data and Code Availability Statement).

### Comparison with commercial traps

The vane traps with translucent panels (henceforth “clear”) were tested against commercial vane traps with solid-coloured vanes (BanfieldBio, Seattle, WA, USA; henceforth “solid”) and modified Townes Malaise traps (Hallmann et al., 2017). The commercial vane traps used two vanes of the same colour (non-fluorescing blue, yellow or white) connected by a funnel to transparent 1.9 L collection jars.

Sampling was conducted in 2023 in Eifel National Park, Germany, near the village of Schleiden-Wolfgarten. The five sampling sites were each located in a different clearing within deciduous mixed forests. At each site, a Malaise trap was installed in a north-south orientation, with the catching bottle facing south. Two of the Malaise traps (MT01-MT02) were equipped with a multisampler (Kirse et al., 2025) and three Malaise traps (MT03-MT05) were equipped with a single collection bottle. At each sampling site, five vane traps were installed at distances of 4 to 6 meters around the Malaise trap (Figure 1). Each site had three single-colour solid vane traps (blue, yellow, and white) and two single-colour clear vane traps (blue and yellow). Traps were active for three consecutive two-week sampling periods from 20 July – 30 August 2023.

**Figure 1.**
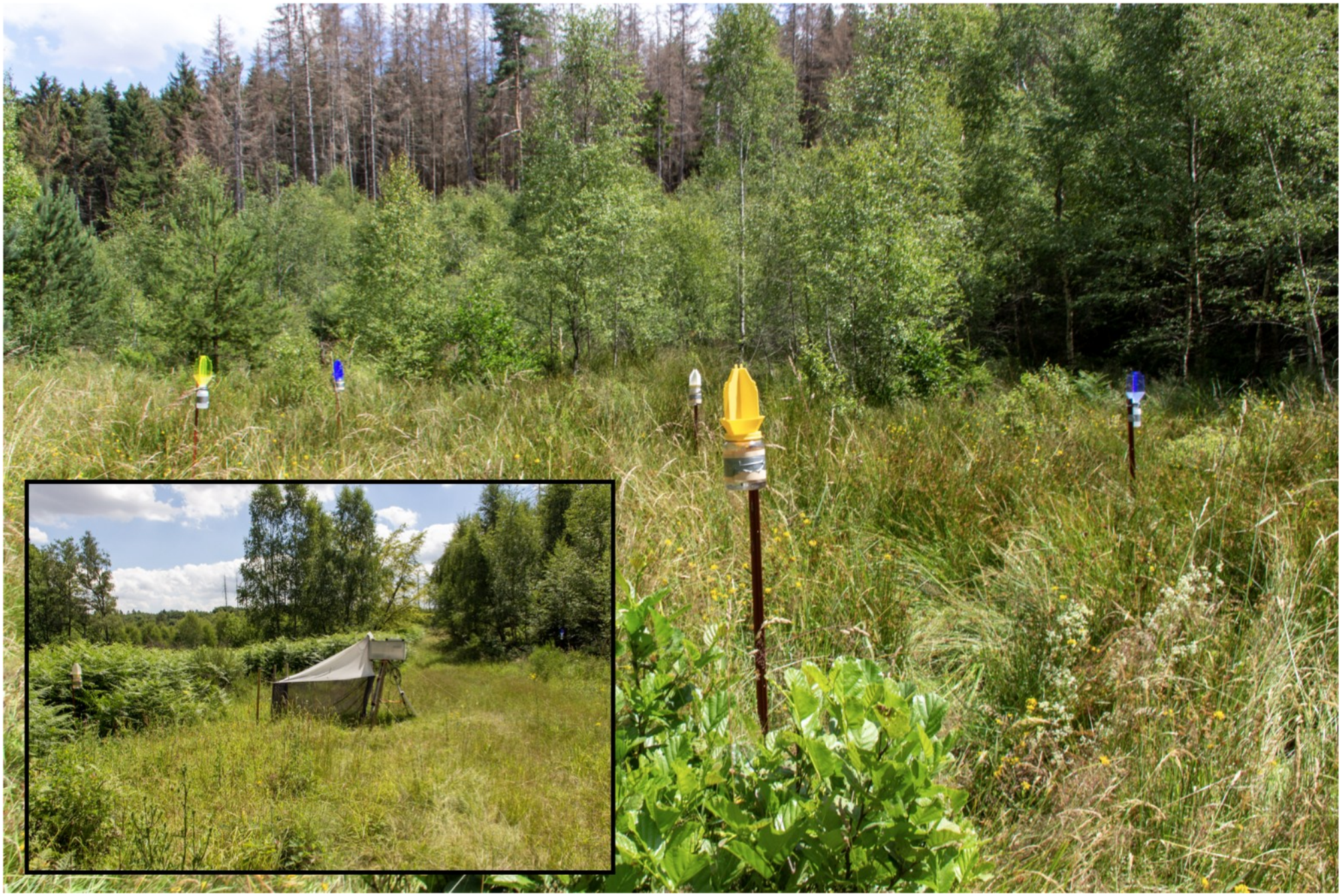
Experimental set-up in the Eifel National Park, Germany. In five different clearings within deciduous mixed forests, a Malaise trap was installed in a north-south orientation, with the catching bottle facing south. Two Malaise traps were equipped with a multisampler (inset photo) and three Malaise traps were equipped with a single collection bottle (not shown). One vane trap of each colour was installed at distances of 4 to 6 meters around the Malaise trap; from left to right: translucent yellow, solid blue, solid white, solid yellow (foreground), translucent blue.

### Sample preparation

Insect bulk samples were sieved through 4 mm stainless steel mesh (4 × 4 mm grid, wire diameter of 0.5 mm) into two size fractions (S: <4 mm; L: ≥4 mm). Resulting size fractions were transferred into 5 mL tubes (Eppendorf, Hamburg, Germany), 30 mL tubes (Nalgene, wide-mouth bottle; Thermo Fisher Scientific, Waltham, MA, USA) or 40 and 100 mL Milling tubes (IKA MT 40 and MT 100, Staufen im Breisgau, Germany), depending on volume of insects. Samples were dried at 50°C (DRY-Line, VWR, Radnor, PA, USA) for 4–6 days before homogenisation using either a Mixer mill (Retsch MM400, Haan, Germany) with metal beads (3 mm for 5 mL tubes/5 mm for Nalgene wide-mouth bottle) for 5 min at 30 s per cycle or an IKA Tube Mill 100 (Staufen im Breisgau, Germany) for 3 min at 25,000 rpm. Approximately 20 mg of homogenised material per sample was transferred into 1.5 mL tubes (Eppendorf, Hamburg, Germany) for DNA extraction. Dried, homogenised samples were weighed (in g; Precision Balance, LPC 313i-C, 611-3825, VWR, Radnor, PA, USA) in their containers and the mean weight (n = 17) of that container type subtracted from the measurement.

DNA was extracted using the DNeasy 96 Blood and Tissue Kit (Qiagen, Hilden, Germany) with minor modifications to the manufacturer‘s protocol (see Kirse et al. 2025). Negative controls used only ATL buffer and Proteinase K without insect powder. Amplicon libraries were prepared using a two-step PCR protocol and the PCR Multiplex Plus Kit (Qiagen; Kirse et al., 2023) and primers fwhF2 (Vamos et al., 2017) and fol-degen-rev (Yu et al., 2012). For PCR 2, PCR 1 products were used as template and Nextera tagging primers for indexing (Nextera, Illumina, San Diego, CA, USA), then normalised using a SequalPrep normalisation plate (Thermo Fisher Scientific, Schwerte, Germany) following the manufacturer‘s instruction with an end concentration of 25 ng per sample (20 μL). Aliquots of 10 μL per sample were pooled, underwent two rounds of left-sided magnetic-bead size selection (SPRIselect; Beckman Coulter, Brea, CA, USA), and were sent to Macrogen Europe (Amsterdam, The Netherlands) for sequencing (HiSeq2500 sequencer, Illumina, San Diego, CA, USA).

### Data analysis

Demultiplexing was performed by the sequencer. Primer pairs were removed using cutadapt 3.5 (Martin, 2011) with the following settings: maximum error rate (e) 0.1, minimum overlap (-O) 20 and minimum sequence length (m) 150. Subsequently, the samples were loaded into QIIME 2 version 2023.2 (Bolyen et al., 2019). Only sequences that had both primers were kept for further analysis. Sequences were truncated to 225 bp, then DADA2 (Callahan et al., 2016) was used for paired-end read merging, quality filtering, chimaera detection and denoising. Sequences with ≥97% similarity were clustered into 8486 operational taxonomic units (OTUs) using VSEARCH (version 2.22.1; Rognes et al., 2016). The LULU algorithm (Frøslev et al., 2017) was applied for further qualitative filtering resulting in 8186 OTUs. Taxonomic assignment was performed against the BOLD database with BOLDigger (Buchner & Leese, 2020), then the results list filtered with the JAMP-Pipeline option.

Statistical analysis was performed in R v 4.6.1 (R Core Team, 2026). Total biomass of all fractions (insect size fractions and time-boxed samples from the multisampler) was summed for each sample. Biomass (log-transformed dry weight in grams) and species richness (number of OTUs assigned to species level) were compared between the trap types using separate generalized linear mixed models (glmmTMB v. 1.1.14; McGillycuddy et al., 2025) with fixed factor trap type (Malaise trap; solid blue, yellow or white vane trap; clear blue or yellow vane trap) and autoregressive correlation structure (ar1) of sampling date (three dates) and sampling location (five sites). The model was checked using DHARMa (v 0.5.0; Hartig, 2026) and responses for trap type predicted using the predict_response function in ggeffects (v 2.2.1; Lüdecke, 2018). Differences in overall community composition were visualised in a bi-plot from a generalised linear latent variable model (gllvm v 2.0.13; Niku et al., 2026) using a presence-absence community matrix.

## Results

### Arthropod biomass, species richness and community composition

In the side-by-side field comparison, the greatest biomass was collected by solid blue and solid white vane traps (Fig. 2a). Biomass collected by MT was similar to that collected by solid yellow or clear blue vane traps, while clear yellow vane traps collected the least biomass. The greatest number of arthropod species were recovered through DNA metabarcoding of samples from Malaise traps (Fig. 2b). Despite the greater biomass, solid blue and solid white vane trap samples did not contain more species than solid yellow vane traps. Clear blue and clear yellow vane traps recovered a similar number of species.

**Figure 2.**
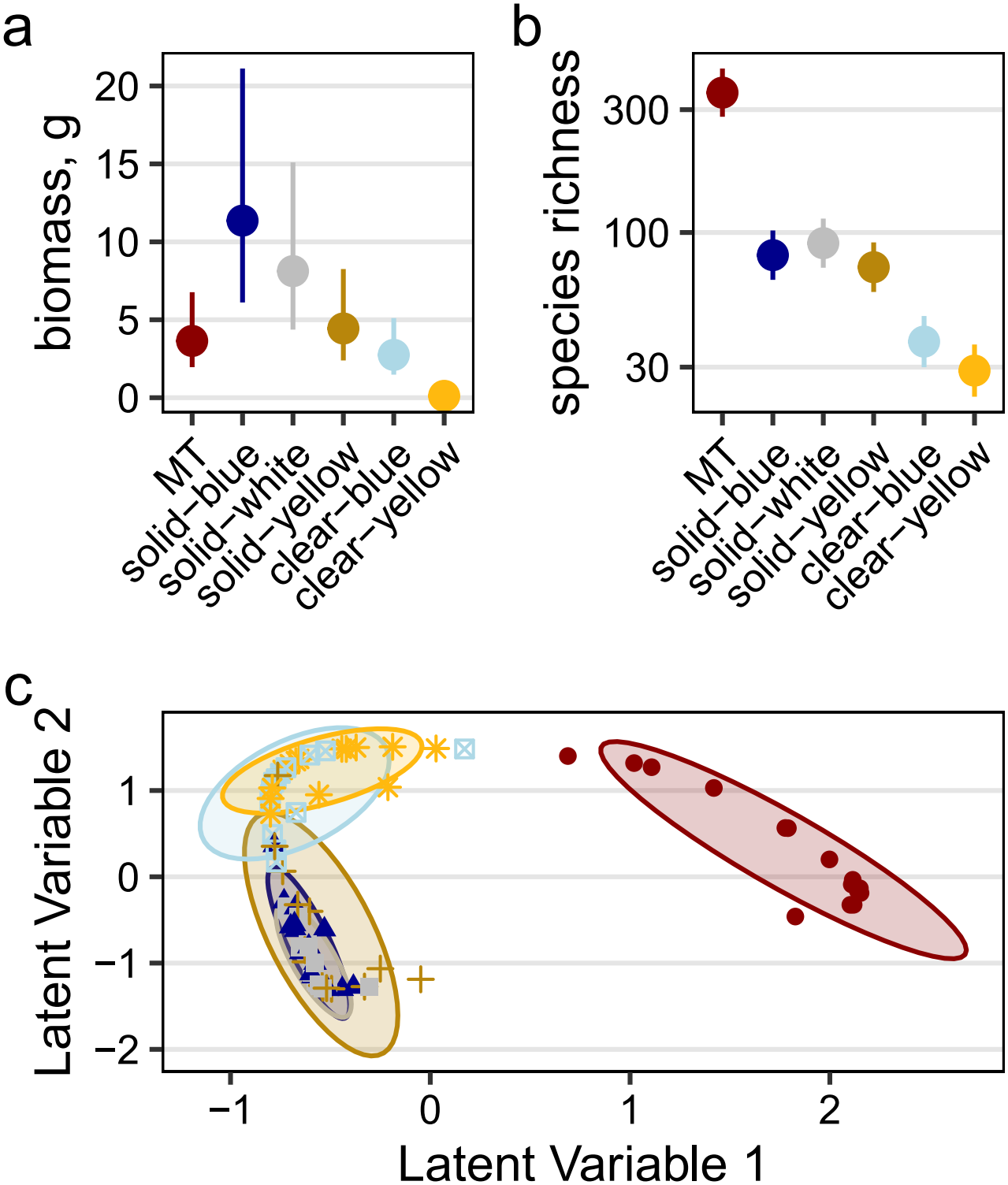
Arthropod biomass and species richness from different trap types. a) Biomass in grams per trapping period, predicted from glmm with log-transformed biomass as response, trap type as explanatory variable and repeated measures as ar1(sampling_round + 0|sampling_site). b) Arthropod species richness per trapping period from metabarcoding, predicted from glmm with species richness as response, trap type as explanatory variable and repeated measures as ar1(sampling_round + 0|sampling_site). MT = Malaise Trap; remaining categories are vane traps with solid or translucent (clear) vanes of the indicated colour. c) biplot illustrating differences in community composition from a generalized linear latent variable model (gllvm).

Communities collected by Malaise traps were clearly differentiated from those collected by all vane traps (Fig. 3). Taxa found in solid-blue and solid-white traps were nearly identical and comprised a subset of the taxa recovered from the solid-yellow vane traps. Communities from the clear-blue and clear-yellow vane traps were similar and most comparable to those collected by the solid-colour vane traps. Of the 2446 OTUs assigned to species level through DNA metabarcoding, the most frequent insect orders were Diptera (958 species), Hymenoptera (632 species), Lepidoptera (242 species), Coleoptera (232 species), and Hemiptera (195 species). Relative proportions of the most frequent orders differed between traps, but Diptera were the most speciose order in all traps. Over the entire test, 45 bee species (Hymenoptera families Melittidae, Apidae, Megachilidae, Andrenidae, Halictidae, and Colletidae) were recovered, with a maximum of 20 bee species in a Malaise trap sample and 9 in a vane trap sample.

**Figure 3.**
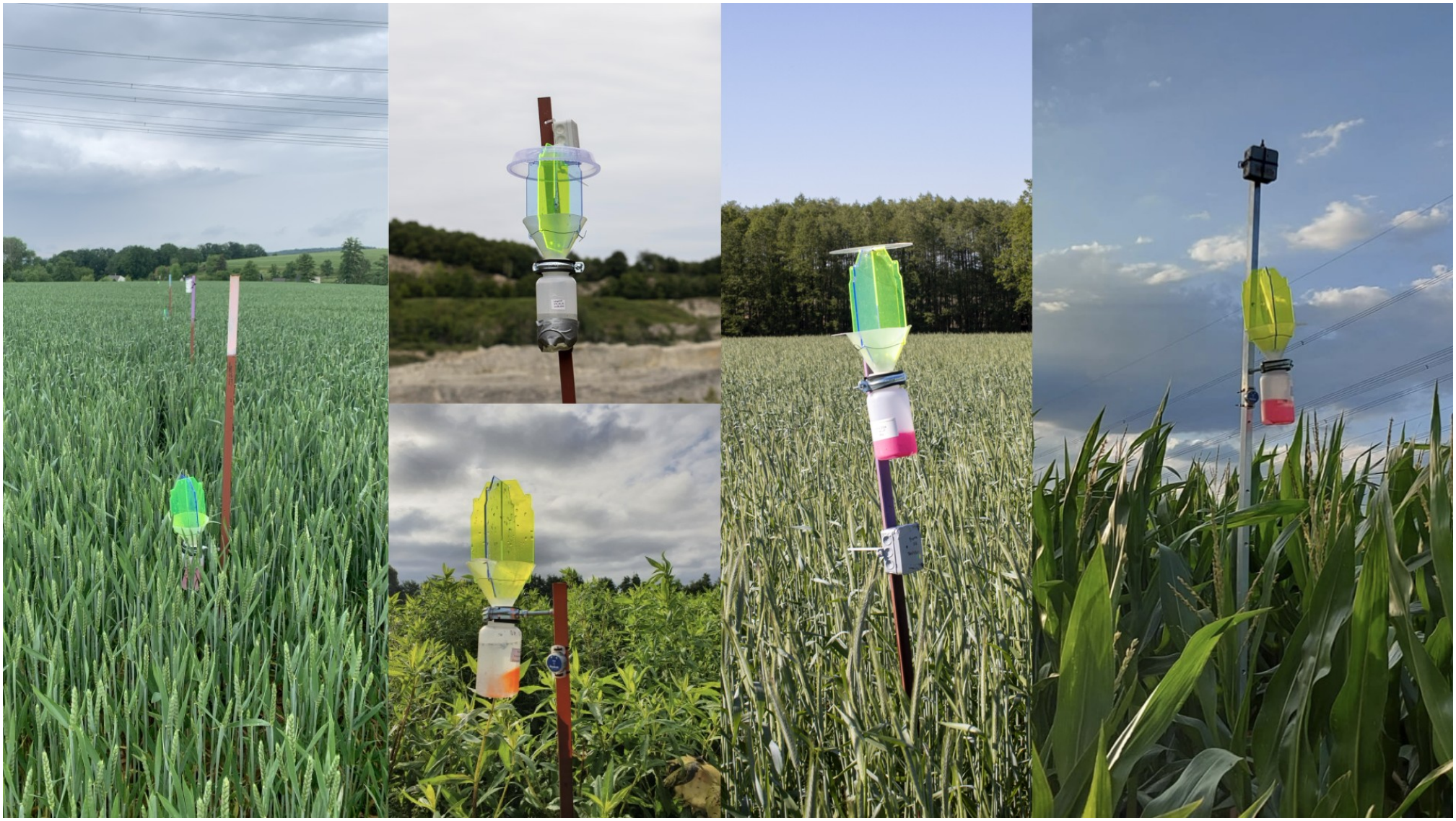
Deployment of the vane trap system on step-in fenceposts in managed landscapes. Pictured applications used traps with one translucent blue and one translucent yellow vane. The post provides a platform for mounting sensors such as passive acoustic monitoring devices or temperature sensors. Traps with weekly bottle changes were operated without roofs, while those changed less frequently added plant saucer or circles of polyacrylic to reduce rainwater collection (centre). Height of the trap is adjusted vertically on the post so vanes capture air-borne insects above the vegetation. A length of aluminium stock bolted to the fence post raises the trap and sensors above tall vegetation (right) while permitting easy access for bottle changes.

### User experience

Our trap system was successfully used in a co-designed study of arthropod communities in agricultural landscapes, in which traps were deployed and maintained by farm personnel on 18 farms across Germany, Austria, and Switzerland for weekly arthropod monitoring over three years (manuscript in prep). In consultation with the farmers, fence posts and collecting bottles were colour-coded to facilitate accurate exchanges and make the traps easy for tractor drivers to see.

Farmers found the system easy to use and had no difficulty temporarily moving then re-setting the traps or replacing parts as needed. Less than 5% of vanes needed to be replaced during that time, mainly due to collisions with farm equipment. Funnel lifespan varied between sites, with funnels in locations with the coldest winter temperatures or most intense sunlight requiring replacement after one year in the field. The modular design meant that replacement vanes could be shipped flat or funnels nested together for shipping.

Researchers have also used these vane traps with stakeholders to monitor mine-site restoration (Schwesig et al., 2026) and in a large-scale pesticide-reduction field experiment (manuscript in prep). The mine-site restoration project deployed the traps for longer periods of time; to reduce rain and debris accumulation, they cut matching slits in a 15 cm plant pot saucer and seated it over the upper flanges as a roof (Figure 3x) or permanently affixed a transparent polyacrylic disk to the top using silicon caulk. In the pesticide-reduction experiment, the traps were installed in 90 fields during the growing season. In all cases, our vane trap system was rated as easier to transport, build, and maintain than the commercial vane traps or Malaise traps.

## Discussion

Here we demonstrate the use of our custom trap design for deployment under a range of field conditions. The translucent vanes attracted far fewer arthropods than solid-coloured traps (Hall and Reboud 2019; Acharya et al. 2022; Fajemisin et al. 2023), but the communities they collect are not directly comparable to those collected with Malaise traps and have limited similarity to those collected using the solid-coloured vanes of commercial vane traps. Contrary to our expectation, traps with solid-coloured vanes captured more biomass of flying insects than the corresponding Malaise trap. Indeed the solid-blue commercial vane traps caught large numbers of wasps and bees resulting in the greatest biomass of all traps, underscoring the high attractiveness to those groups. In contrast, our custom-made traps with translucent blue vanes did not attract large numbers of insects. In general, both the traps with translucent blue and yellow vanes yielded insect biomass comparable to the range of Malaise traps. Thus our comparison demonstrates how adjusting the transparency or intensity of the coloured vanes can fine-tune the attractiveness of the trap or target specific taxa.

Like all traps, the vane trap presented here does not provide a perfect picture of arthropod biodiversity (Prendergast et al. 2020). Total species richness of all vane trap types and colours was significantly lower than in Malaise traps and collected community composition differed between traps with solid-coloured vanes, translucent vanes, and Malaise traps. While some studies have found vane traps to accurately represent the family-level insect diversity (Hall and Reboud 2019), we find that certain taxa are under-represented in the samples compared to our observations in the field. This is in line with previous work suggesting that vane traps catch fewer Diptera species than bee bowls and pan traps (Short et al. 2023).

In particular, larger or more agile insects are seldom caught. Notably, we found that hoverflies (Diptera: Syrphidae) appear to use the trap as a landmark, perching on it or defending it as territory but only seldom falling in. Butterflies (Lepidoptera) were also observed landing on the trap, but then flying off again after having touched the surface or catching themselves in the base of the funnel then working themselves free, similar to observations with other vane trap models (Hall and Reboud, 2019; Acharya et al., 2022). This limitation is shared by pan traps (Missa et al. 2009; Vrdoljak & Samways 2012). Various spider (Araneae) species built webs between the vanes or between the trap and the fence post, avoiding capture themselves while capturing insects that would have otherwise been collected in the trap.

Overall, the improved vane trap system presented here provides a flexible open-source platform for user-friendly biodiversity monitoring. Trap contents can be manually or automatically sorted, photographed for image-based identification, or used for destructive or non-destructive molecular genetic analysis. A modified collection bottle could potentially collect DNA traces (eDNA) from captured arthropods without killing them, and provide the basis for practical large-scale, minimally disruptive insect biodiversity monitoring.

## Acknowledgements

We thank our farmer network for valuable practitioner feedback during development and long-term testing of in-field operation under standard farming conditions, and the LIB lab team for assistance with sample preparation and processing. Permits were authorised by the administration of the Eifel National Park (ENP), Germany in collaboration with Sönke Twietmeyer, resort research & documentation. We are grateful to ENP Ranger Christian Deutz for access to field sites and Marimel Mayer for measuring absorption curves of the vanes.

